# LANTERN: turning shelved archives into AI-ready evidence

**DOI:** 10.64898/2026.12.02.770824

**Authors:** Stéphane Guerrier, Yuming Zhang, Sébastien Feser, Hesham M. Ismail, Magali Zeisser Labouèbe, Tianxi Cai, Leonardo Scapozza

**Author notes:** Stéphane Guerrier and Yuming Zhang contributed equally to this work; their order is alphabetical. Tianxi Cai and Leonardo Scapozza jointly supervised the project and contributed equally as senior authors; their order is alphabetical.

## Abstract

AI learns from publications, which mainly record what worked. LANTERN, an open-source pipeline, turns multilingual laboratory notebooks into searchable, linked records tied to source pages. From one laboratory’s 17-year archive, it recovered 502 studies that can be explored via chatbot. The laboratory’s papers omitted 81% of sampled results and 6 of 23 research lines. Pooled across archives, such records could help scientists find overlooked results and AI learn from failures.

---

AI is now used throughout the laboratory sciences to plan experiments and predict their outcomes, but what it can learn depends on the records available for training. ^1,2^ These data come mainly from publications, patents and curated databases, sources that tend to report work that succeeded or was novel enough to publish. ^3,4^ Failed and negative experiments are largely absent, and excluding them can degrade model learning. ^5–7^ Some of these failures are useful “hard negatives”: plausible approaches that failed under the conditions tested. They can help models distinguish promising choices from similar ones that may fail. The gap is widest where failure is common: in drug discovery, for example, hundreds of molecules, protein constructs and assay conditions are tried for every one that works. Much of this work is missing from publications, leaving scientists and AI models with an incomplete record of what was tried. Publications often leave it unclear whether an idea has never been tried or was tried without success. These situations provide different information when deciding what to test next. A model trained only on published work may suggest approaches a laboratory has already ruled out. This unreported experimental record forms part of what is known as “dark data”. ^8^ Surveys have estimated how much dark data exists, ^9^ but counting what a laboratory actually tried requires access to its experimental records in a readable form.

That record exists in archived research materials, such as laboratory notebooks. They are created before decisions about publication are made and retain what papers often leave out: conditions that were tried, measurements never reported, controls that failed, protocol changes, and the point at which work stopped. Together, they provide a fuller picture of the work. For AI, these records offer evidence often missing from publications, including negative results and experimental details that may explain why outcomes differ. Much of this knowledge otherwise stays within a laboratory and may be lost when the investigators leave the institution.

We built LANTERN to render dark data visible, usable and shareable across research groups and institutions. It is an open-source pipeline that turns unstructured notes, handwritten or digital, ^10^ into linked, readable records that can be exported and joined to others, without requiring a field-specific format (Fig. 1a–c and Methods). LANTERN transcribes these notes and organizes their contents into records that can be searched, linked across archives and analyzed computationally. Each record represents a concept, such as a target, a method, a study or a publication, and begins with a plain-language summary a general reader can follow. Those records are the points in Fig. 1d, and their links are the lines. Four agents build this network (Fig. 1b) by interpreting sources, integrating records, linking concepts and validating outputs. They assemble records from fragmented or incomplete notes and identify relationships while preserving links to the sources. One concept can be written in many ways (e.g., TNF, TNF-α, TNFα), so a dictionary is needed to keep them on a single record. Where a controlled vocabulary exists, it can simply be applied. Where none exists, such as in pharmacochemistry, LANTERN builds a dictionary from the archive, using rules and information in the records to group terms, and incorporating a laboratory’s own vocabulary when available (Fig. 1c). Because LANTERN is open-source, other researchers can reproduce the workflow. Its record format is also designed for sharing and linking data across research groups.

**Figure 1:**
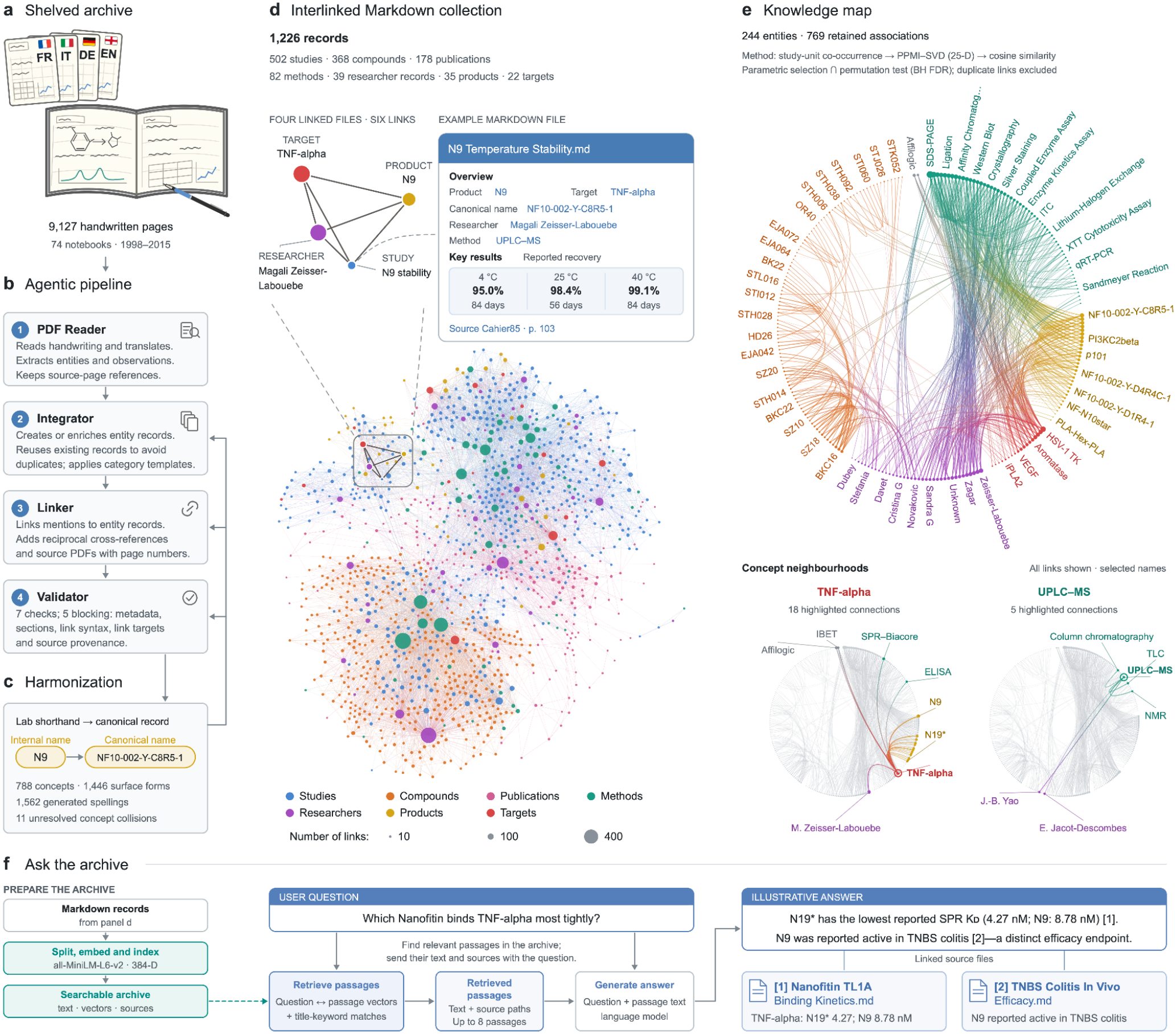
From a shelved archive to a queryable collection. **a**, 9,127 handwritten pages in 74 notebooks (1998–2015), in four languages. **b**, Four agents transcribe and translate, integrate records, link references and validate the output. **c**, A dictionary groups alternative names for the same concept. **d**, 1,226 records with plain-language summaries and citations to source pages. Points represent records, lines cross-references and point size the number of links. **e**, Representation learning maps entities co-occurring within studies; links pass two independent tests. TNF-α and UPLC–MS neighborhoods are shown below. **f**, A chatbot retrieves relevant passages and returns answers with source records.

As a pilot, we applied LANTERN to one academic pharmacochemistry laboratory. The laboratory studies how molecular structure controls pharmacological activity and eventually therapeutic efficacy (producing proteins, measuring how compounds bind them, and designing better ones) for targets in cancer, infectious and neglected diseases, neuroprotection, ophthalmology and muscle disease. We recovered its complete archive, spanning 1998 to 2015: 74 bound volumes, 9,127 handwritten pages, predominantly in French and also in Italian, German and English (Fig. 1a). LANTERN produced a network of 1,226 records, including 502 studies, each joined to the others it cross-references (Fig. 1d). We then used representation learning to identify patterns across the records. The resulting knowledge map (Fig. 1e and Methods) captures inferred associations across studies: which methods went with which targets, which compounds crossed programs and who did what. Researchers can explore the collection through a chatbot that allows interactive exploration and cites the records behind each statement (Fig. 1f). Two reviewers independently audited 19 studies from a stratified sample against the source pages, rating faithfulness an average 4.7 of 5 (Methods). The pilot shows that a complete laboratory archive can be converted into structured records for researchers and AI models. Comparing these records with the laboratory’s publications allows unpublished work to be quantified.

Four examples from our study illustrate what LANTERN recovered from one laboratory’s archive (Fig. 2). First, we can estimate how much recorded work never reaches the literature. In a sample of 59 individual results from 40 study records, 81% appear in none of the laboratory’s 178 papers (Fig. 2a and Methods). Six of the 23 lines of work behind those records produced no paper at all. What the papers miss includes negative results, abandoned work and unreported measurements such as potencies. Second, we can reconstruct the laboratory’s know-how: what it preferred, and what it learned to avoid. For example, the knowledge map links bevacizumab to asymmetrical flow field-flow fractionation (AF4), a separation technique coupled to detection of protein quaternary structure, which the laboratory adopted before it gradually became standard for antibody work during the 2010s, ^11^ but not to surface plasmon resonance (SPR), the usual binding assay (Fig. 2b and Methods). This is not because SPR was never tried. In a 2012 project to stabilize antibodies in solution, ^12^ the notebooks record four weeks of failed SPR attempts to measure adenosine monophosphate binding; AF4 then showed that binding indirectly. Third, the notebooks can reveal what was tried, what failed, and what changed along the way. In a project to develop a teragnostic molecule for herpes simplex virus thymidine kinase, ^13^ a suicide gene used in cell-based therapies, two fluorination attempts failed on different intermediates. What finally worked was a differently protected molecule, not a different reagent. The archive holds 117 such candidate pairs, each recording what went wrong and most of them what was changed (Fig. 2c and Methods). Fourth, the notebooks contain overlooked results, along with the experimental details needed to understand them (Fig. 2d and Methods). For example, in 2012 the laboratory found a compound (Maybridge DP00966) about seven times more potent against a cancer-related protein-protein interaction than an inhibitor published eleven years later. ^14^ Such results may point to opportunities worth revisiting, for instance for combination therapies in cancer. The archive highlights the importance of considering experimental context when interpreting results, particularly the risk of artifacts leading to misleading conclusions. Indeed, differences in assay conditions and aggregation of the L-enantiomer at Asp5 of TRP601^15^ during the assay prevent a direct comparison of results produced in different laboratories. This compound’s records document variable concentrations after dilution, highlighting the need to verify compound form and formulation when interpreting recovered results.

**Figure 2:**
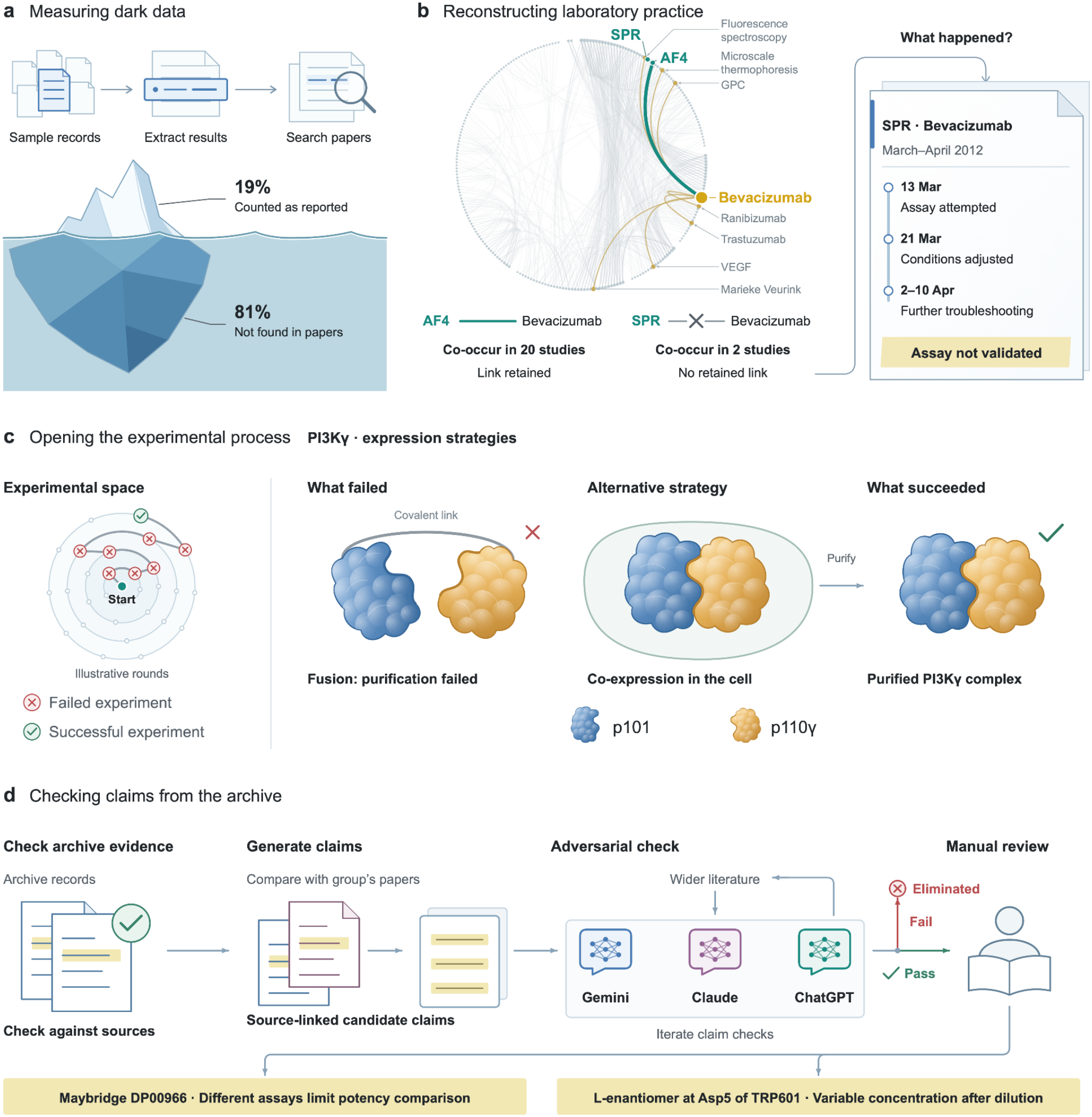
What the recovered archive supports. **a**, Among 59 results sampled from 40 study records, an estimated 81% were absent from the laboratory’s 178 indexed papers. **b**, The map retains AF4–bevacizumab (20 studies) but not SPR–bevacizumab (2 studies). Notebooks nevertheless document four weeks of unsuccessful SPR assay development. **c**, 117 candidate pairs link studies labeled as failures and successes. In the example, co-expressing the PI3Kγ subunits yielded a purified complex after four failed fusion constructs. The experimental space at left is schematic. **d**, Claims linked to their sources are checked against the laboratory’s papers and wider literature. Examples show limits to potency comparisons across assays (Maybridge DP00966) and variable concentration after dilution (L-enantiomer at Asp5 of TRP601).^15^

AI models could learn from publications as well as from laboratory archives, once the archives are made accessible and readable. Our examples come from one laboratory, but the same pipeline can extract records from other archives and make them available for search, analysis, and exploration through the chatbot. Records from multiple archives can then be combined to show more of what has been tried across a field. ^16^ Each laboratory runs the pipeline on its own machines and shares only the finished records. Recovering an archive can therefore benefit the laboratory by creating a searchable record of past work while enabling its evidence to be shared with the wider community. Scientists can search these records for useful results and see what failed or what was changed, helping them to avoid similar mistakes. AI models can learn from failed experiments and their conditions, which are often missing from publications. Across pooled archives, this could help models distinguish ideas that have not been tested from approaches that have already failed and better guide the next experiments. ^5–7^ As more laboratories share their records, researchers could see which problems recur, which changes help, and which results deserve another look. Together, these archives could provide a fuller record of what the field has tried and learned.

## Methods

LANTERN converts a laboratory’s written sources, handwritten or digital, into a collection of linked records that can be searched, exported and analyzed computationally. Each record is stored as a Markdown file and is traceable to its source pages. Record categories are defined by templates in configuration files rather than in code. In this section, we illustrate the LANTERN pipeline with our pilot study at a pharmacochemistry laboratory, using pilot-specific record categories (e.g., compounds, targets, and products).

### Data Sources

LANTERN accepts two types of sources: published papers and archived research materials, handwritten or digital. In this pilot, the archived materials were handwritten laboratory notebooks. Digital papers, whether from the laboratory itself or other research groups, can be processed directly. In contrast, handwritten notebooks require recovery and digitalization of the information they contain, which is the primary focus of this pilot.

#### The handwritten notebooks

The archive comprises the complete 74 bound laboratory notebooks maintained by the Scapozza laboratory at the University of Geneva and its collaborators between 1998 and 2015. These notebooks are handwritten and predominantly in French, with some writing in Italian, German and English. They contain prose, tables, drawings, and pasted instrument printouts (Fig. 1a). Thirty-six researchers are named in the archive. The notebooks were scanned into PDFs preserving the original page boundaries, without text recognition or correction, allowing the pipeline to process the original page images. In total, 9,127 pages were processed, with one four-page section withheld for logistical reasons. The scans were divided into 495 sections of up to 20 pages, irrespective of study boundaries, for pipeline processing. As a result, individual studies may span multiple sections.

#### The publications

We included all papers indexed in PubMed under the principal investigator’s name, without restrictions on publication date or affiliation, yielding 178 papers as of September 2026. Each paper is represented by a record containing its PubMed metadata and abstract, citations to other papers in the publication set, and links to archive entities mentioned in its title or abstract. These records are generated by code without using language models. Full texts were obtained for 175 of the 178 papers and referred to when an analysis requires information beyond the record, such as to determine whether a paper mentioned a particular result.

### The LANTERN Pipeline

LANTERN processes notebooks in chunks. For each chunk, the orchestrator calls four large language model (LLM) agents in sequence: a *PDF reader*, which extracts experimental information and identifies the entities they mention; an *integrator*, which assigns the extracted information to records; a *linker*, which connects related records; and a *validator*, which checks the resulting records against predefined rules. Although the agents retain no context between chunks, the record collection is built incrementally to consolidate information across chunks and notebooks.

#### Record structure

Record categories are configured according to the notebook content. For this pilot, we selected seven categories: one episodic category and six entity categories. A study record describes an episode of research, whereas the six entity categories (compound, product, method, target, researcher and publication) describe entities referenced by studies.

Study records contain the study type, outcome status, responsible researcher, date range, associated methods, compounds, products, and targets, extracted numerical values, and a free-text description. Outcome status takes one of six values: success, failure, partial, inconclusive, in progress, or unknown.

Entity records share a common structure comprising an identifier, category-specific attributes, and references to associated studies. A *compound* record describes a chemically synthesized small molecule, whereas a *product* record describes a biologically produced substance, such as an expressed protein, an engineered binding construct, or an antibody. A *method* record describes a synthetic or analytical laboratory technique. A *target* record describes a protein or enzyme targeted by the study. A *researcher* record identifies the notebook author. A *publication* record represents one of the 178 papers described above.

Records are interconnected through hyperlinks. When a study mentions a compound, method, or target, the name links to the corresponding entity record, enabling navigation through the collection. These links are created by the linker described below and represented by the edges in Fig. 1d. Study records also retain provenance information, including their source chunks and notebook pages. Some records contain links to external databases for further reference. These external links are explicitly marked and excluded from all downstream analyses.

#### PDF reader

The PDF reader is the foundational step of the pipeline. Subsequent agents rely exclusively on its output, so information missed during reading cannot be recovered downstream.

Conventional document processing, which segments each page into regions and runs character recognition over each region, is challenging for handwritten notebooks with irregular layouts. This archive presents additional challenges, as it was recorded by different writers in multiple languages with inconsistent styles across a 17-year time period. Benchmarks for language models on handwritten text have only recently emerged. ^10^ Therefore, the reader works as a person would, interpreting the scanned pages directly based on contextual information rather than predefined layouts.

Given the page images of a chunk, the reader returns a structured extraction containing the responsible researcher and, for each experiment, its dates, purpose, materials, methods, results, and conclusions. It also identifies relevant entities (products, compounds, methods, targets, and sources) and classifies the study type. Translation into English is integrated into the extraction process, with only short phrases that are difficult to translate retained in their original language. The extraction is saved to a working file for the next agent.

#### Integrator

The integrator performs the main reasoning tasks of the pipeline: assigning extracted information to existing or new records and identifying study boundaries.

For each extracted entity, the integrator searches the corresponding category directory for a matching name rather than comparing record contents. New information is added to matching records, and new records are created for unmatched names. This approach minimizes information loss and avoids uncertain merges. However, it may lead to multiple records for the same concept, which are subsequently reconciled through vocabulary harmonization.

Study boundaries are determined by content rather than page boundaries. A new study begins when the technique, experimental campaign, construct, or research question changes. Thus, studies spanning multiple chunks are reconstructed incrementally, while multiple studies on the same page generate separate records.

Both entity matching and study segmentation are guided by LLM prompts rather than deterministic rules, so repeated runs on the same pages may produce different records.

#### Linker

The linker processes the records produced by the integrator and creates links wherever one record references another, regardless of category. For example, study records can link to associated methods and compounds. Since a record may have multiple mentions of the same entity, the linker may generate multiple links within it.

Each link consists of the name as it appears in the text, annotated with the category of the referenced record. Since the links are embedded within records rather than stored separately, the collection’s relational structure can be reconstructed by parsing the records.

For links to product, method, and researcher records, the linker also creates reciprocal links in the referenced records.

#### Validator

The validator evaluates records against a fixed checklist. To pass validation, a record must satisfy the following five requirements: (i) all required header fields are present, including the correctly specified responsible researcher; (ii) study, researcher, and product records contain all template-required sections, with none empty; (iii) each link specifies both the name and category of its referenced record, allowing unambiguous resolution; (iv) each referenced record exists; and (v) the source chunk and notebook pages are specified.

Two additional checks flag potential issues without blocking validation: (vi) whether the text is in English, contains no placeholders, and reports plausible values; and (vii) whether reciprocal links are present where required.

#### Models and inference settings

All four agents called Anthropic’s Claude through its command-line client, using Claude Opus (claude-opus-4-8) with the xhigh reasoning effort. All other generation parameters used their default settings.

### Vocabulary Harmonization

The same concept may appear under different names across the archive, resulting in duplicate records. To address this, a dictionary is constructed after record generation to relate name variants to concepts without modifying the records (Fig. 1c).

The dictionary covers five entity categories (compounds, methods, researchers, products, and targets) and groups records by name. Simple variants are reconciled using predefined rules, such as pET30 and pET-30 or TNF-α and TNFalpha. Other variants are reconciled only when their equivalence is explicitly documented in a record (e.g., a compound and its chemical name, or a target and its corresponding gene name) or in an internal dictionary.

No external dictionaries were used in this pilot. Each name variant is traceable to a record, the internal dictionary, or a predefined rule. However, the harmonization mechanism supports external dictionaries, allowing laboratories to supplement record-derived names with their own naming conventions.

The resulting dictionary contains 788 concepts, each with an identifier, a preferred term, and associated name variants. It comprises 3,008 variants, including 1,446 obtained from the records and internal dictionary and 1,562 generated by rules, leading to approximately four variants per concept on average. Of the 788 concepts, 234 are identified by local codes extracted from the text. Ambiguous mappings are recorded: 24 variants were involved in 11 concept collisions, five of which were between compounds. These mappings are left unresolved and deferred to human experts for adjudication.

### The Recovered Archive

#### The record collection

The archive yielded 1,226 records: 502 studies, 368 compounds, 178 publications, 82 methods, 39 researchers, 35 products and 22 targets (Fig. 1d). The records contain 48,850 links, of which 14,334 are distinct after collapsing repeated links within each record. Of these, 479 are self-references, occurring when a template field or summary links to the record’s own identifier. Fig. 1d represents links between records as undirected edges, with an edge connecting two records whenever either references the other. Excluding self-references, the resulting graph contains 9,831 edges.

During the initial run of the pipeline, blocking validation failures were logged to a review file without halting processing. Header fields were incomplete in 27 records, required sections were missing in 48, and provenance information was missing in 34. In addition, 45 links referenced entity records that did not exist. Nearly all failures occurred in entity records created from mentions of methods or targets in study records rather than directly from notebook pages. Of the 502 study records, all derived directly from notebook pages, seven lacked a section required by the template. The identified issues were subsequently corrected.

In the final collection, all records passed the five blocking checks. The two nonblocking checks flag issues without requiring correction. Of the 502 study records, 18 contain at least one line of untranslated French. Translation into English is therefore complete for approximately 96% of study records. Reciprocal links were present for 4,024 of the 9,831 record pairs (41%).

#### Knowledge map

Whereas links in Fig. 1d represent explicit references between records, the knowledge map (Fig. 1e) identifies implicit associations between entities based on their co-occurrence across studies.

Following the ARCH framework ^17^ developed for electronic health records, we construct entity embeddings from study-level co-occurrences. Entity mentions within each study record are encoded as binary indicators, regardless of frequency. Records exceeding 500 lines additionally contribute section-level observations at half weight. Pairwise co-occurrences are quantified using positive pointwise mutual information (PPMI), which measures how often two entities occur together relative to their marginal frequencies. ^18^ Truncated singular value decomposition of the PPMI matrix yields a 25-dimensional embedding for each entity, and associations between entities are quantified by the cosine similarity of their embeddings.

We adapted ARCH in two aspects. First, ARCH uses observations from a fixed time window that are of comparable size by construction. However, laboratory records vary substantially in length, motivating the section-level weighting described above. Second, ARCH uses a closed-form normal approximation for statistical inference on cosine similarities, which does not account for the variability introduced by the embedding estimation. We therefore complement the analytical test with a permutation test.

Candidate associations are identified using the ARCH Fisher-z screen based on a normal approximation. Two filters are then applied to further narrow down the candidates: an elastic-net adjustment for entities from the same category, and a requirement of minimum two co-occurrences. These steps yield 2,607 candidate associations among 315 entities.

The permutation test is applied separately to all 56,616 entity pairs. Using the curveball algorithm, ^19^ we generate 10,000 permutations that preserve the frequency of each entity and the number of entities in each study. Study-level and section-level observations are permuted separately. The entire procedure, from co-occurrence estimation to cosine similarity calculation, is repeated for each permutation, and two-sided empirical p-values are then computed.

P-values from each test are adjusted separately across all 56,616 pairs at a 5% false discovery rate. The final knowledge map retains candidate associations that pass both tests, yielding 769 associations among 244 entities. Of these associations, 23% are supported by two studies and 43% by three or fewer, with a median of four studies and a maximum of 130.

#### Asking the archive

The collection supports natural-language queries, such as *What did the laboratory try against this target, and what failed?* (Fig. 1f). The system enables the retrieval of relevant passages from the collection to provide context for answer generation.

During preprocessing, each record is divided into passages of up to 1,000 characters at section boundaries or, for longer sections, at line boundaries. This yields 13,527 passages, each encoded as a 384-dimensional embedding using the locally deployed all-MiniLM-L6-v2 model. The model has an input limit of 256 wordpieces, so passages exceeding this limit are truncated during encoding.

The query is answered in three steps. First, the query is embedded using the same model, and passages are retrieved based on the cosine similarity of their embeddings to the query embedding. In parallel, keyword search identifies records whose titles match the query. Records whose full title match the query receive higher scores than those whose titles are only partially matched. These complementary retrieval methods capture both exact identifiers and semantic similarities. Second, the retrieval results are merged, ranked, and reduced to the top eight passages. Keyword scores are prioritized over cosine similarity scores to favor exact name matches. Third, the query and retrieved passages are provided to a hosted language model to generate an answer. The supporting passages are displayed alongside the answer to facilitate verification.

### Evaluation

We evaluated LANTERN in two ways: how accurately the records capture information from the handwritten notebooks and what research questions can be addressed using the resulting collection.

#### Accuracy of the records

To assess the accuracy of the records, two experts from the laboratory that maintained the notebooks compared the records with the original notebook pages. We randomly sampled 19 study records across the 14 study types, with at least one record from each type and allocation roughly proportional to type size. The largest study type contained 135 records, while four contained only one each.

The reviewers independently evaluated the sampled records using a standardized review sheet containing one row per record and links to the record and the scanned notebook pages it cited. Using the source pages as a reference, the reviewers assessed study type, status, researcher, dates, methods, compounds, targets, and numerical values. Each field was marked as correct, incorrect, or not applicable. The reviewers also rated overall record accuracy on a scale from 1 to 5, with 5 indicating that the record accurately reflected the notebook, and provided written comments.

The average overall score of 4.7 out of 5 for both reviewers. They agreed on all assessments of study type, status, and dates. Errors and disagreements were found in the assessments of methods, numerical values, and the responsible researcher.

Most disagreements were due to ambiguous handwriting. For example, one reviewer noted confusion between the digits 1 and 7, and two other records were flagged for a JZA/JLA substitution. Other disagreements were attributed to translations from Italian or German and the interpretation of tables and drawings. Resolving these cases require domain expertise or knowledge of the laboratory’s work that is not documented in the notebooks.

#### Measuring dark data

A study record may contain multiple results. We define a result as an outcome for a named object under a specified experimental condition. To sample across different periods and researchers, we divided the records into nine groups based on when the work was conducted (three periods) and how much each researcher contributed to the archive (three levels). We sampled 40 study records across these groups. Each record was then divided into individual table rows, list items, or sentences, and eight of these segments were randomly selected per record. Of the 320 sampled segments, 59 contained a result.

A result was considered published if it appeared in one of the 178 PubMed-indexed papers authored by the principal investigator, restricting the search to papers published from the first year of the corresponding study record onward. For each result, search terms included the identifier, numerical value, and terms describing the experimental context. The full texts of eligible papers were searched, and retrieved passages were reviewed to determine publication status. A result was classified as published if any eligible paper reported it under any of the recorded conditions. Given the scale of the review, result identification, publication assessment, and study grouping were performed by an LLM agent (claude-opus-4-8 with the xhigh reasoning effort) following a predefined protocol.

Of the 59 results, we estimated that 81% of results were not published in the 178 papers, with more weights given to results from longer records. Since multiple study records describe continuing work by the same researcher on the same target, we also assessed publication at the level of research lines. We grouped the 40 study records into 23 research lines and found that six were not represented in any of the 178 papers.

#### Learning how the work happened

The knowledge map reveals patterns in the laboratory’s experimental practices, showing which methods were repeatedly used with particular materials or targets. However, it does not indicate whether these experiments succeeded. This information can be found in the underlying study records.

Of the 769 associations, 114 connect a method to a product. For example, asymmetric flow field-flow fractionation (AF4), a separation technique used to characterize protein quaternary structure, appeared alongside the antibody bevacizumab in 20 studies, suggesting its recurring use in work on this antibody. Other associations, such as isothermal titration calorimetry with viral thymidine kinase and digitonin with the enzyme iPLA2, similarly point to methods used in work on particular targets.

When associations are absent from the knowledge map, the study records also reveal what was attempted but did not work. In 2012, the laboratory sought to identify small molecules that stabilize antibodies in solution. Surface plasmon resonance (SPR), a technique for measuring binding affinity, co-occurred with bevacizumab in two studies but did not meet the statistical criteria for inclusion in the knowledge map. The records show that the laboratory spent four weeks attempting to measure the binding of adenosine monophosphate to bevacizumab using SPR, without successfully validating the assay. In contrast, AF4 showed the same binding indirectly through its effect on the antibody’s quaternary structure. The records thus reveal not only which methods were used, but also which approaches failed and how other methods contributed to the research work.

#### Opening the experimental process

While published papers typically emphasize successful results, the records also capture failed attempts and the changes researchers made before succeeding. We linked unsuccessful studies to later successful ones to examine how experimental approaches evolved.

Each study record was assigned an outcome status (success, failure, partial, inconclusive, in progress, or unknown). We paired studies using explicit cross-references or by matching records with the same researcher and target or product, ordered by date. This yielded 235 candidate pairs linking an unsuccessful study (failure, partial, or inconclusive) to a successful one. Among these, 117 started with a study labelled as failure, all of which described what went wrong. Of these 117 pairs, 90 also documented what was changed and how the problem was resolved, and 70 recorded methods that were added.

In one project, the laboratory developed a theranostic molecule targeting herpes simplex virus thymidine kinase. Two fluorination attempts failed on different intermediates, but the reagent from the second attempt succeeded on a differently protected intermediate. In another project, four attempts to fuse the two PI3K subunits failed. Expressing the subunits together instead produced a complex stable enough for extraction and purification.

#### Examining potential scientific claims

To assess whether LANTERN could uncover new scientific claims from the archive, we examined results in the study records and checked whether they had already been published or appeared to contradict the literature. Results that were unpublished or potentially contradictory were considered candidate claims if they were clearly documented in the notebook and traceable to a source page.

In an exploratory review of approximately 25 study records, we identified 10 candidate claims. Candidates were scored by the strength of their evidence, ease of verification, and risk of making the claim. We further used three LLMs (Gemini, Claude, and ChatGPT) to check potential claims for prior publication, compound identity, assay comparability, and data quality. Claims that passed these automated checks were reviewed by human experts to determine whether they were genuinely novel and supported by the original experimental evidence.

Two examples show what expert review can reveal. In the first example, a 2012 study reported that Maybridge DP00966 inhibited the β-catenin–BCL-9 interaction, with a half-maximal inhibitory concentration (IC50) of 0.1 µM. This appeared more promising than a 3-phenylpiperidine inhibitor published eleven years later, with an IC50 of 0.72 µM. ^14^ However, expert review found that the IC50 values were measured under different experimental conditions and were not directly comparable. The dissociation constants (K_D_), which were comparable, instead indicated weaker binding for the archived compound (0.467 versus 0.26 µM). Furthermore, the compound’s scaffold class had already been published for this pathway, ^20^ and its archived measurements lacked raw experimental traces. These findings weakened both the novelty of the claim and the supporting evidence, so the expert set it aside.

In the second example, the records documented potential experimental limitations of TRP601, a substituted pentapeptide being developed as a neuroprotective agent for neonatal brain injury. ^15^ During preformulation and formulation development, its active Asp5 L-enantiomer exhibited several physicochemical limitations, including aggregation (with disordered aggregates of 1–2 µm), undetectable aqueous solubility, a 500-fold variation in solubility depending on the vehicle, highly variable concentrations in 10% DMSO, and racemization to the inactive D-enantiomer at pH 7. Expert review identified these properties as potential sources of systematic artifacts in subsequent experiments. Thus, apparent agreement between independent findings might reflect shared experimental limitations rather than genuine corroboration.

### Ethics and Data Protection

#### Status of the study

This work analyzes laboratory notebooks and published papers rather than human participants or their health data, and therefore does not constitute research on human beings under the Swiss Human Research Act.

#### Ownership and legal basis

The notebooks and the research data they contain are the property of the University of Geneva. Under Article 15 of the Geneva *Loi sur l’Université*, intellectual creations and research results produced by University employees in the exercise of their functions belong to the institution, with the exception of copyright in publications; the same provision applies to students. The notebooks accordingly remained with the University when their authors left, and the University holds the right to publish records derived from them.

#### Named researchers

Researchers’ names are retained rather than removed: the records are not anonymized, and all identified researchers who are not authors are credited in the Acknowledgements. The notebooks contain no health information or other special-category personal data concerning the researchers themselves, and the names are in any case already public through the publications those researchers co-authored. Every identified researcher whose notebooks appear in the archive was sent the manuscript before submission.

#### Third-party material

Some entries concern compounds, constructs and materials supplied by collaborators. These are covered by the agreements under which the work was carried out, which permit the University to publish the results. One restriction applies to the released records: Nanofitin constructs are identified by designation only, and their sequences are withheld pending agreement with Affilogic.

## Data and Code Availability

The scans of the handwritten laboratory notebooks used in the pilot are available under controlled access. The code, agent prompts, and record templates are available at https://github.com/stephaneguerrier/lantern.

## Acknowledgements

The authors gratefully acknowledge the contributions of the researchers who documented their experimental work in the laboratory notebooks examined in this study: Julie Brévaux; Habiba Davet; Sachin Dubey; Pura Eiroa; Samuel Espy; Maria Fogli; Maria Vittoria Fogli; Patricia Graven; Amina Haouala; Etienne Jacot-Descombes; Benjamin Kiening; Katia Lazzati; Martina Mitrovic; Alessandra Monaco; Ivana Novakovic; Alexandre Orsato; Elena Pacini; Olivia Racine; Pierre Schelling; Anja Stoffel; Chiara Tarantelli; Sébastien Tardy; Martina Ullisch; Oscar Vadas; Marieke Veurink; Louis Victorion; Jean-Bertrand Yao; Andreja Vujicic Zagar; Sébastien Zimmer.

The authors acknowledge financial support from the European Union’s Seventh Framework Programme (FP7), the Swiss National Science Foundation (SNSF), the Swiss Commission for Technology and Innovation (CTI), Duchenne Parent Project Netherlands (DPP-NL), SMA Europe, the Fondation suisse de recherche sur les maladies musculaires (FSRMM), AFM-Téléthon, and the European Molecular Biology Organization (EMBO) during the period (1998 to 2015) in which these laboratory notebooks were produced. The authors also acknowledge financial support from the Swiss Cancer League, the University of Geneva, Innosuisse (grant 121.127 IP-LS), AFM-Téléthon (grant 25127), and the SNSF (grants 225284, 10004089, 216582, 232557, and 233323).

